# Deletion of neuronal BAG3 Isoleucine-Proline-Valine (IPV) domains increases glial reactivity

**DOI:** 10.64898/2026.12.06.771760

**Authors:** Sofia Julia Kaplan, Heng (Henry) Lin, Gail V.W. Johnson

**Affiliations:** Department of Anesthesiology and Perioperative Medicine, University of Rochester, 601 Elmwood Ave, Box 604, Rochester, NY 14620 USA

## Abstract

Neuroinflammation is a major driver of neurodegenerative disease and leads to neuronal toxicity and protein aggregation. One important regulatory protein that is upregulated in response to inflammation is Bcl-2-associated athanogene Cochaperone 3 (BAG3). BAG3 contains two isoleucine-proline-valine (IPV) domains that mediate functional interactions with heat shock protein beta-6 (HSPB6) and heat shock protein beta-8 (HSPB8). These interactions contribute to the clearance of protein aggregates that accumulate in response to cellular stress and inflammatory signals. We hypothesized that loss of the BAG3 IPV domains in neurons may disrupt autonomous and non-autonomous cellular physiological processes and contribute to neuroinflammation. To investigate this hypothesis, we generated *Thy1-CreERT2 BAG3^fl/fl^* mice, which allow for the conditional, in-frame deletion of exons 2 and 3, encoding the IPV domains, in neurons (*BAG3 ΔEx2-3*). Immunohistochemical (IHC) analysis using glial fibrillary acidic protein (GFAP) and ionized calcium-binding adaptor molecule 1 (Iba1) as markers of astrocytes and microglia, respectively, revealed increased astrocyte density and enhanced microglial reactivity in *BAG3 ΔEx2-3* mouse brains. Increased neuronal oxidative stress may contribute to the observed astrocytic response following deletion of the BAG3 IPV domains, as indicated by increased 4-hydroxynonenal (4-HNE) immunoreactivity, a marker of lipid peroxidation and oxidative stress. Additionally, IHC revealed an increase in NLRP3 (NLR family pyrin domain containing 3), a component of a major driver of neuroinflammation, the NLRP3 inflammasome. Thus, the IPV domains of BAG3 may play a major role in mediating the ability of BAG3 to support neuronal health and attenuate neuroinflammation in neurological conditions.

## Introduction

Neurodegenerative diseases (NDs) are devastating progressive conditions characterized by neuronal loss [1]. NDs include Alzheimer’s disease (AD), Amyotrophic lateral sclerosis (ALS), Parkinson’s disease (PD), Huntington’s disease (HD), Multiple Sclerosis (MS), and Frontotemporal Dementia (FTD). Neuroinflammation is critical to protecting the brain against pathogens and repairing the brain after injury, but chronic neuroinflammation can drive the progression of NDs [2–4]. During neuroinflammation, microglia and astrocytes release inflammatory cytokines, reactive oxygen species, and reactive nitrogen species [5–8]. Bcl-2-associated athanogene Cochaperone 3 (BAG3) is a critical protein for regulating key drivers of chronic neuroinflammation by promoting autophagy that leads to degradation of protein aggregates. BAG3 also suppresses the NLRP3 (NLR family pyrin domain containing 3) inflammasome [9]. BAG3 contains multiple domains, including a WW domain near its amino terminus, followed by two Ile-Pro-Val (IPV) motifs, then a proline-rich region (PXXP), and finally, as with other BAG family proteins, the carboxy-terminal BAG domain. Each domain of BAG3 facilitates specific protein-protein interactions [10]. For example, the amino-terminal WW domain binds to proline-rich ligands that play roles in tumor suppression, cancer development, and cell adhesion [11,12]. The PXXP domain, which is a binding site for the motor protein dynein, facilitates cargo transport towards the minus end of microtubules and thus contributes to peri-nuclear aggresome formation for eventual transport to the proteasome [13]. The C-terminal BAG domain of BAG3 interacts with the ATPase domain of Hsp70 to mediate processes such as apoptosis and autophagy [14]. The IPV domains are essential for BAG3’s interactions with small heat shock proteins, such as HSPB6 and HSPB8, which play a fundamental role in mediating the proteostatic function of BAG3 [15,16]. For example, the BAG3-HSP70-HSPB8 complex is necessary for the maintenance of proteostasis [17]. Further, the HSPB8-BAG3 complex is essential for mounting an efficient stress response by maintaining the KEAP1-Nrf2 antioxidant signaling axis [18], and the HSPB8-BAG3 complex plays a key role in the targeting of misfolded proteins to the autophagy pathway [15]. These and other data demonstrate that the interaction of BAG3 with HSPB8 and other small heat shock proteins through its IPV domain is essential for its function in maintaining cellular homeostasis.

There is an increasing awareness that in neurodegenerative conditions, glial cells, and in particular microglia and astrocytes, respond by taking on a more reactive phenotype. A key aspect of this reactive phenotype is the formation and assembly of the inflammasome, with NLRP3 playing a pivotal role in mediating the neuroinflammatory response. In AD, there is an increase in inflammasomes that mediate the pathogenic processes [19–21]. Crosstalk between microglia and astrocytes is critical to maintain brain homeostasis, including processes involved with blood-brain barrier function and neuroinflammation [22,23]. Under healthy conditions, astrocytes support key physiological functions including synaptogenesis, neurotransmission, ion homeostasis, secretion of growth factors, and blood-brain barrier permeability [24–27]. During AD progression, activated microglia initiate resting astrocytes to convert into reactive astrocytes, leading to the production of neurotoxic factors and acceleration of AD pathology [5,28]. Given the essential role of the BAG3-HSPB8 signaling complex in maintaining cellular proteostasis, the goal of this study was to investigate how deletion of the BAG3 IPV domain in neurons affects non-cell autonomous cell physiological processes. In the present study, *Thy1-CreERT2*; *BAG3^fl/fl^* mice were generated by crossing *Thy1-CreERT2* (SLICK-H line) mice [29] with *BAG3^fl/fl^* mice (from the International Knockout Mouse Consortium). Tamoxifen treatment of these mice resulted in recombination-induced in-frame deletion of exons 2 and 3 of BAG3 in a subset of neurons. Immunohistochemical staining (IHC) of the astrocytic marker glial fibrillary acidic protein (GFAP) revealed increased astrocyte density in samples with neuronal BAG3 ΔEx2-3 and an increase in microglial reactivity. This suggests that the IPV domains in BAG3 in neurons are essential for maintaining homeostasis and signaling glia to maintain a “non-reactive” state. Furthermore, increased expression of markers of oxidative stress in samples with neuronal BAG3 ΔEx2-3 indicates that increased glial reactivity may be mediated by oxidative stress. We observed increases in a marker of oxidative stress (4-hydroxynonenal (4-HNE)) and increases in NLRP3 immunoreactivity, suggesting that the IPV domains of BAG3 in neurons may play a key role in mediating BAG3 function and thus the neuroinflammatory response.

Overall, the results of this study indicate that deletion of the IPV domains of BAG3, and thus its interaction with small heat shock proteins, in a subset of neurons, results in non-cell autonomous effects, including increased glial reactivity, increased oxidative stress, and markers of neuroinflammation, all of which are associated with neurodegenerative diseases. Thus, the IPV domains of BAG3 likely play an important role in mediating BAG3 function in neurodegenerative processes.

## Materials and methods

### Mice

All mouse procedures were approved by the University Committee on Animal Resources of the University of Rochester (protocol # 2007-023E). Animals were maintained on a 12 h light/dark cycle with access to food and water ad libitum. Mice were administered SR-buprenorphine (1 mg/ kg SQ) before surgery. Intrahippocampal AAV injections were performed under isoflurane anesthesia as described in Lin et al., 2022 [30]. Mice were monitored daily for the first week after surgery, and if they showed any signs of distress (weight loss, lack of grooming, hunched posture, etc.), they were humanely euthanized. Mice carrying the *BAG3* knockout-first conditional-ready allele (C57BL/6N-Atm1Brd Bag3tm1c (EUCOMM)Hmgu/J) were obtained as heterozygotes from the International Knockout Mouse Consortium at the Mary Lyon Centre at MRC Harwell, Oxfordshire, UK (MGI Allele ID: MGI:4436101). *Thy1-CreERT2* (SLICK-H line; *Thy1-Cre* mice) mice [29] were obtained from Jackson Laboratories (Bar Harbor, ME, USA, Stock No. 012708). These mice were bred to create *Thy1-CreERT2;BAG3^fl/fl^* mice, and the genotyping was done according to the provider’s instructions. To verify the gene recombination, AAV9-hSYN1-DIO-tdTomato-WPRE (Vector BioLabs, Malvern, PA, USA) was intrahippocampally injected into *Thy1-Cre*; *BAG3^fl/fl^* and *Thy1-Cre* mice at 16 months of age. Cre recombinase was activated in 17-month-old male and female mice by administering tamoxifen (Sigma, St. Louis, MO, USA, T5648) dissolved in corn oil at a concentration of 20 mg/ml and at a dose of 0.25 mg per g of body weight of tamoxifen per day by oral gavage for 5 d. This treatment regimen of *Thy1-CreERT2;BAG3^fl/fl^* mice was used to generate the BAG3 ΔEx2-3 mice. Controls (CTRL) were *Thy1-Cre* treated with the same dose of tamoxifen [29]. Mice were collected at 19 to 20 months of age. Briefly, mice were deeply anesthetized and perfused with phosphate-buffered saline (PBS) as described previously [31]. The cortex and hippocampus of one hemisphere were dissected and stored at -80^°^C for further processing, and the other half was fixed with 4% paraformaldehyde for sectioning and immunohistochemical analysis.

*Nestin-Cre; BAG3^fl/fl^* mice were used at 24 months of age and were described previously [31].

### RNA Extraction

Because treatment of *Thy1-CreERT2;BAG3^fl/fl^* mice with tamoxifen results in Cre recombinase activation only in neurons, we used 24-month-old male *Nestin-Cre; BAG3^fl/fl^* mice, where Cre recombinase activity is active in all neural cells early in development, allowing for an analysis of brain samples to determine the excision of exons 2 and 3 from BAG3. We also used 24-month-old *Nestin-Cre; BAG3^fl/+^* (heterozygous for BAG3 floxed allele) and *BAG3^fl/fl^* mice without Nestin-Cre (control). RNA was isolated from 50 mg tissue samples using TRIzol. After vortexing, incubation, and centrifugation, the top aqueous layer was collected, and chloroform was added at a ratio of 0.2 ml chloroform/ 1 ml TRIzol, shaken vigorously for 15 s, and incubated at 25°C for 5 min. The samples were then centrifuged at 12,000 x g for 15 min at 4°C. The top aqueous layer was then transferred to a HiBind RNA mini column and total RNA was isolated from tissue samples using the E.Z.N.A. Total RNA Kit I (Omega Bio-tek, Norcross, GA, USA; Cat. No. R6834) according to the manufacturer’s protocol. The A260/A280 ratio was measured to confirm the purity of the RNA.

### Reverse Transcription and cDNA sequencing

Reverse transcription-quantitative PCR (RT-qPCR) was performed using the qScript One-Step RT-qPCR Kit (Quantabio, Beverly, MA, USA). Each 20-µL reaction contained 100 ng of total RNA, 4 µL of qScript One-Step Reverse Transcriptase Supermix, and nuclease-free water. PCR amplification was performed in a 50 µL reaction volume containing 25 µL of Powerpol 2X PCR mix with dye from Abclonal Cat. No. RK20719 (Promega, Madison, WI, USA), 1 µM each of forward primer (Primer 1: 5′-GACCCTAACCCAGCATGAGC-3′; Primer 2: 5’-GGAAGGCCACCCCATATACC-3’) and reverse primer (Primer 1: 5′-GGGTTGGGTAACAGGTGGAG-3 ′; Primer 2: 5′-GTTTTCGGGTTGGGTAACAGG-3′), and 10 ng of template DNA. The reactions were carried out in a MyCycler™ Thermal Cycler System #1709703 (Bio-Rad, Hercules, CA, USA) with the following program: initial denaturation at 95°C for 45 seconds, followed by 40 cycles of 98°C for 10 s, 52°C for 30 s, and 72°C for 45 s; and a final extension at 72°C for 2 min. Amplification products were separated on 3% agarose gels. DNA fragments excised from the agarose gel were purified using the E.Z.N.A.® Gel Extraction Kit (Omega Bio-tek, Norcross, GA, USA) according to the manufacturer’s instructions and sent to Plasmidsaurus (Eugene, OR, USA) for next-generation sequencing.

### Immunoblotting

The immunoblot procedures were performed as described in [31]. In brief, hippocampal tissue lysates were denatured in 1x SDS sample buffer at 95°C for 10 min and then loaded onto each lane of 15% SDS-PAGE gels. After electrophoresis was performed on the samples, the proteins were transferred onto nitrocellulose membranes. Membranes were then blocked in TBST (0.1% Tween-20) containing 5% non-fat dry milk for 1 hour at room temperature. Primary antibodies were diluted in blocking solutions and incubated overnight at 4°C. Primary antibodies used include BAG3 (ProteinTech, Rosemont, IL, USA, Cat #: 10599-I-AP, 1:400 dilution) and Beta-actin (Cell Signaling Technology, Danvers, MA, USA, Cat #: 8457S, 1:2500 dilution). Membranes were then incubated with a secondary antibody for 1 hour at room temperature. Membranes were then washed and visualized by enhanced chemiluminescence, and images captured using the KwikQuant™ Imager (Kindle Biosciences, LLC, Greenwich, CT, USA). The intensity of each band was quantified using Image Studio Lite (LI-COR Biosciences, Lincoln, NE, USA). Beta-actin was used as a loading control.

### Immunohistochemistry

Brain slices (30 μm) were prepared as previously described [31]. Sections were mounted on poly-D-lysine coated slides (Thermo Fisher Scientific, Waltham, MA, USA), and antigen retrieval was performed as previously described [31]. The sections were incubated with rabbit primary antibodies in 5% BSA in PBS overnight at 4°C. Primary antibodies include BAG3 (Novus Biologicals, Centennial, CO, USA, Cat #: NBP1-86429, 1:200 dilution, polyclonal, rabbit), GFAP (Cell Signaling Technology, Danvers, MA, USA, Cat #: 3670S, 1:1000 dilution, rabbit, monoclonal), NeuN (Millipore, Burlington, MA, USA, Cat #: MAB377, 1:400 dilution, mouse monoclonal), Iba1 (rabbit, polyclonal, Abcam, Waltham, MA, USA, Cat #: AB5076, 1:400 dilution), PHF1 for p-tau Ser396/404 (mouse, gift from Dr. P. Davies, 1:1000 dilution), 12E8 for p-tau Ser262 (mouse, gift from Dr. P. Seubert, 1:200 dilution), Anti-4HNE (Millipore, Burlington, MA, USA, Cat #: AB5605, 1:200 dilution, goat polyclonal), NLRP3 (rabbit, polyclonal, Proteintech, Rosemont, IL, USA, Cat #: 30109-1-AP, 1:200 dilution), and ASC (rabbit, monoclonal, Cell Signaling Technology, Danvers, MA, USA, Cat #: 67824T). The next day, slices were incubated for 1 h at room temperature with Alexa Fluor™-conjugated secondary antibodies including Alexa Fluor™ 488 polyclonal donkey-anti-rabbit (Jackson Laboratories, Bar Harbor, ME, USA, Cat # 111-545-045, 1:400 dilution) or Alexa Fluor™ 594 polyclonal donkey-anti-rabbit (Invitrogen, Carlsbad, CA, USA, Cat #A21207, 1:400 dilution). Alternatively, they were labeled using the MOM kit (BMK-2202, Vector BioLabs, Malvern, PA, USA), followed by three washes with PBS and labeling with Streptavidin Alexa Fluor™ 488 (BioLegend, San Diego, CA, USA, Cat #: 405235, 1:400 dilution) or Streptavidin Alexa Fluor™ 594 (Jackson Laboratories, Bar Harbor, ME, USA, Cat #: 168730, 1:1000 dilution). The brain sections were mounted with EMS Glycerol Mounting Medium With DAPI and DABCO™ (Electron Microscopy Sciences, Hatfield, PA, USA) or Hoechst 33342 (Anaspec Inc., Fremont, CA, USA, Cat # AS-83218, 1:40,000 dilution). The slides were imaged using an Olympus (Center Valley, PA, USA) FV1000 confocal microscope at 40 X magnification. The resulting images were pseudocolored for illustration purposes.

### Image Analysis

ImageJ was used to quantify integrated density, percent (%) area, measure total area, and the Cell Counter plug-in was used to count the number of astrocytes stained for GFAP. Integrated density was used to quantify 4-HNE staining. Percent (%) area was used to quantify staining of tau isoforms. The Cell Counter plug-in was also used to count the number of microglia stained for Iba1 for normalization of Skeleton Analysis data. Mean fluorescent intensity was used to quantify staining of NLRP3. The code for the ImageJ macros used to perform the immunohistochemical analyses to quantify integrated density, percent (%) area, total area, and colocalization analysis is available publicly in the github repository https://github.com/sofiajkaplan/immunohistochemical_staining_analysis_tools.

Intensity_Analysis was used for **Fig 3, Figs 5–8**, and **Supporting Figs 1-3**. Colocalization_Analysis was used for **Figs 3C and 5D**.

### Sholl Analysis

Sholl analysis was performed according to the procedure in [32]. To graph the intersections per radii, radii were binned into intervals of 4 units between 0 and 64 µm.

### Skeleton Analysis

Skeleton analysis was performed according to the procedure in [33]. Images were converted to 8-bit and the Skeletonize3D plugin in ImageJ (Developed and maintained at https://imagej.net/plugins/skeletonize3d) was used to create a skeletonized image. The Analyze Skeleton Plugin (Developed and maintained at https://imagej.net/plugins/analyze-skeleton/) was used on the skeleton image to quantify the number of process endpoints and length. The number of microglial cells was counted for each image and used to normalize the data to calculate the microglia process length/cell.

### Statistical Analysis

GraphPad Prism (GraphPad Software, San Diego, CA, USA) was used to plot graphs and perform statistical analysis (n=3 for control (CTRL), n=3 for BAG3 ΔEx2-3). ImageJ was used to quantify relative changes in fluorescent intensity. Unpaired Student’s t-test, Welch’s t-test and Mann-Whitney U test were used to determine statistical significance between the groups.

## Results

### Excision of the BAG3 IPV domains from tamoxifen treated *Thy1-CreERT2;BAG3^fl/fl^*

In order to address the hypothesis that loss of the BAG3 IPV domains disrupts neuronal processes and may contribute to glial reactivity and inflammation, a mouse model was established that resulted in excision of exons 2 and 3, which contain the IPV motifs (**Fig 1**). The Nestin promoter system was used for pan-cellular Cre-recombinase-mediated excision to obtain clear RNA sequencing results [34]. *BAG3^fl/fl^* mice without Nestin-Cre were used as a control. First, to confirm Cre recombinase-mediated excision of exons 2 and 3 and that the reading frame remained intact in the excised fragment containing exon 1 fused to exon 4, primer pairs 1 and 2 were designed. Primer set 1, consisting of a forward primer targeting Exon 1 and a reverse primer targeting Exon 4, amplifies an approximately 980-bp fragment in the control sample (**Fig 2, blue star/box**). Following Cre-recombinase-mediated excision, the recombined allele is expected to generate a 253-bp fragment in which Exon 1 is directly fused to Exon 4 (**Fig 2, red star/box**). The PCR product was sequenced, and these results confirmed the production of the 253 bp truncated fragment, with translation starting at ATG, as indicated by the amino acid sequence (AAs) reading through from exon 1 directly into exon 4 (**Fig 2)**.

**Fig 1.**
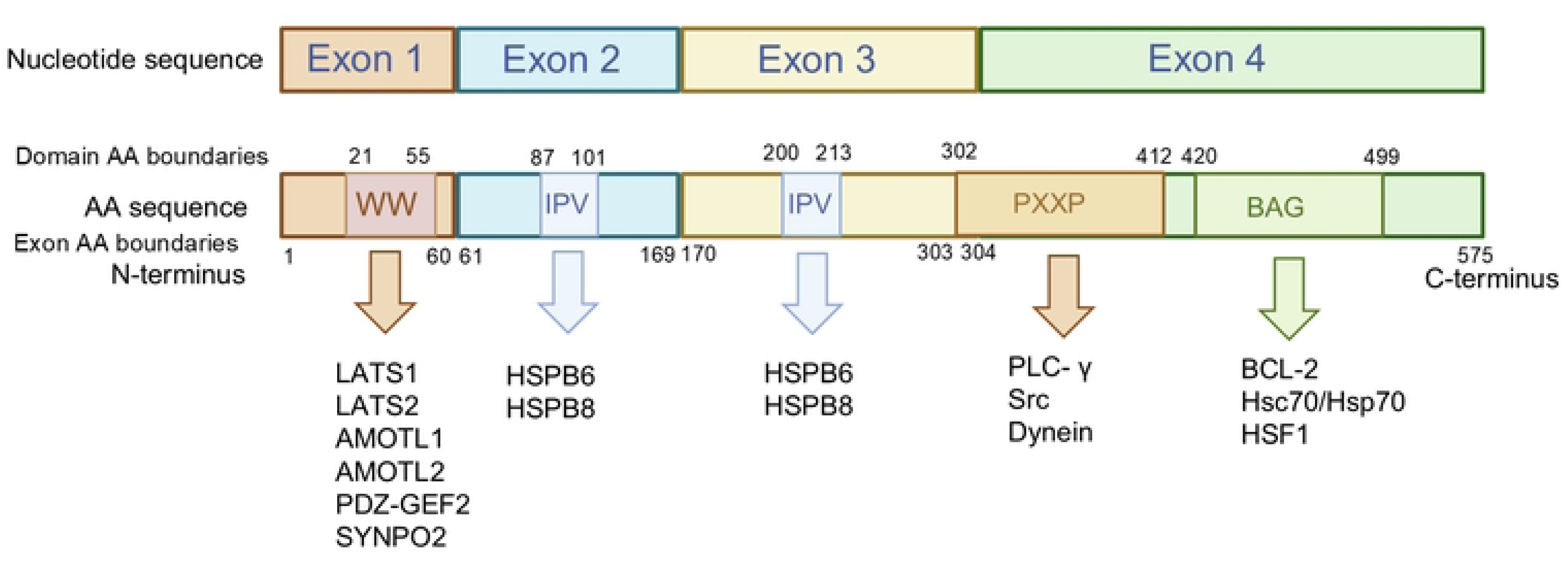
Illustration of BAG3 nucleotide sequence, amino acid sequence, and domain organization and interactions. The nucleotide sequence encoding BAG3, composed of four exons (Exons 1-4), is shown above. The corresponding amino acid sequence is shown below, containing the WW domain (WW), two IPV motifs (IPV), PXXP domain (PXXP), and BAG domain (BAG). The numbers above the domains denote the domain boundaries, and the numbers below the domains denote the amino acid numbers of the exon boundaries. Figure based on [10].

**Fig 2.**
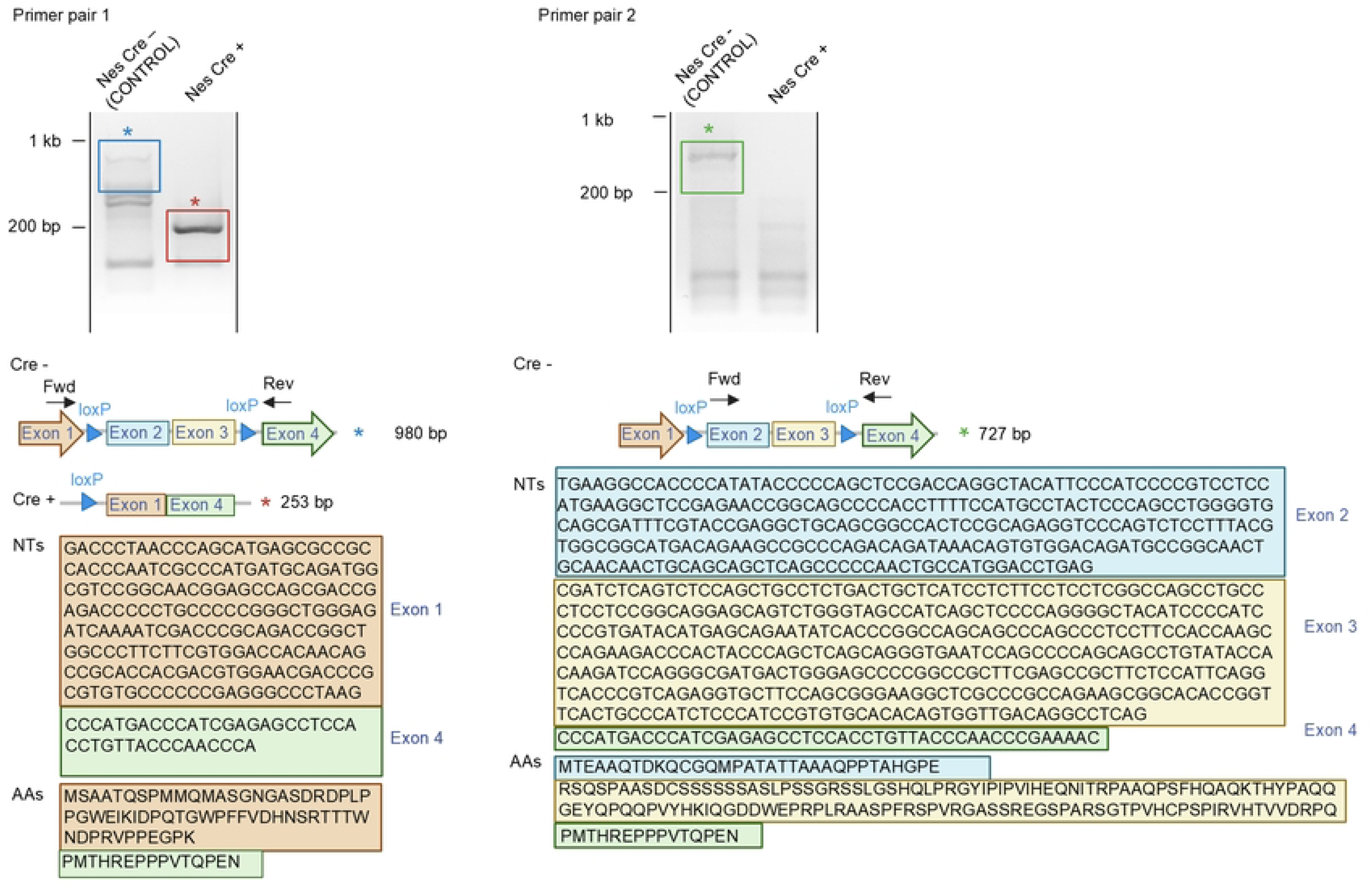
Confirmation of BAG3 Excision. Primer pairs 1 and 2 (positions of forward and reverse primers indicated with black arrows) were used to confirm Cre recombinase-mediated excision of exons 2 and 3 of BAG3. The expected product size using primer pair 1 without Cre recombination is 980 bp (indicated with a blue star). Black lines denote where the gel was cropped to include only one replicate of each group (Nes Cre + or Nes Cre – (CONTROL)) amplified by primer pairs 1 or 2. After Cre recombinase-mediated excision, an in-frame deletion produces a fragment containing exon 1 fused to exon 4 (indicated with a red star). This fragment was sequenced, and NTs indicate its nucleotide sequence. Nestin (Nes) Cre-negative samples (Nes Cre-) (CTRL) contained an approximately 980 bp PCR product using primer pair 1 consistent with the expected size of amplification of the full-length product (nucleotide and amino acid sequence not shown). Primer pair 2 confirmed that *BAG3^fl/fl^*; *Nestin-Cre* samples lacked Exons 2-3, with only Nes Cre - samples yielding a 727 bp fragment (boxed in green), whose nucleotide sequence was confirmed via Next Generation sequencing and indicated by NTs. The amino acid product for both sequenced fragments is indicated by AAs.

The primer pair 2 further confirmed excision of exons 2 and 3 of BAG3 by the Cre recombinase, as a 727 bp fragment *was* amplified from *BAG3^fl/fl^* mice, with a forward primer internal to exon 2 and the reverse primer at the beginning of exon 4 (**Fig 2, green box).** The translated amino acid sequence is in frame and matches the full-length BAG3 polypeptide. In contrast, there was no product in the samples from *BAG3^fl/fl^*; *Nestin-Cre* mice. These data confirm that Cre recombinase results in an in-frame deletion of exons 2-3 of BAG3.

To investigate the role of the IPV domain of BAG3 in the regulation of neuronal function, Thy*1-CreERT2;BAG3^fl/fl^* mice were treated with tamoxifen, which results in selective expression of Cre recombinase in a subset of neurons. Tamoxifen-induced Cre recombinase expression is accompanied by constitutive eYFP expression in the same neurons [35]. Immunoblot analysis was also performed to probe for BAG3 ΔEx2-3 in the tamoxifen-treated *Thy1-CreERT2;BAG3^fl/fl^* mice (**Fig 3**). There was no significant decrease in BAG3, which is expected as the excision occurs only in a subpopulation of neurons [29] and BAG3 is expressed in almost all cell types in the brain [36]. Additionally, tamoxifen-induced recombination in the SLICK H mice does not take place in all neurons, a factor that additionally needs to be considered [29]. This blot confirmed the excision of exons 2 and 3 of BAG3 after tamoxifen treatment due to the appearance of an approximately 42 kDa truncated fragment (the BAG3 antibody used recognizes an epitope in exon 4, the BAG domain). **Figure 3** shows the extra bands generated by loxP excision. The loxP recombination excises exons 2 and 3. Exons 1 and 4 are fused, generating a new fragment at approximately 40 kDa (**Fig 3**).

**Fig 3.**
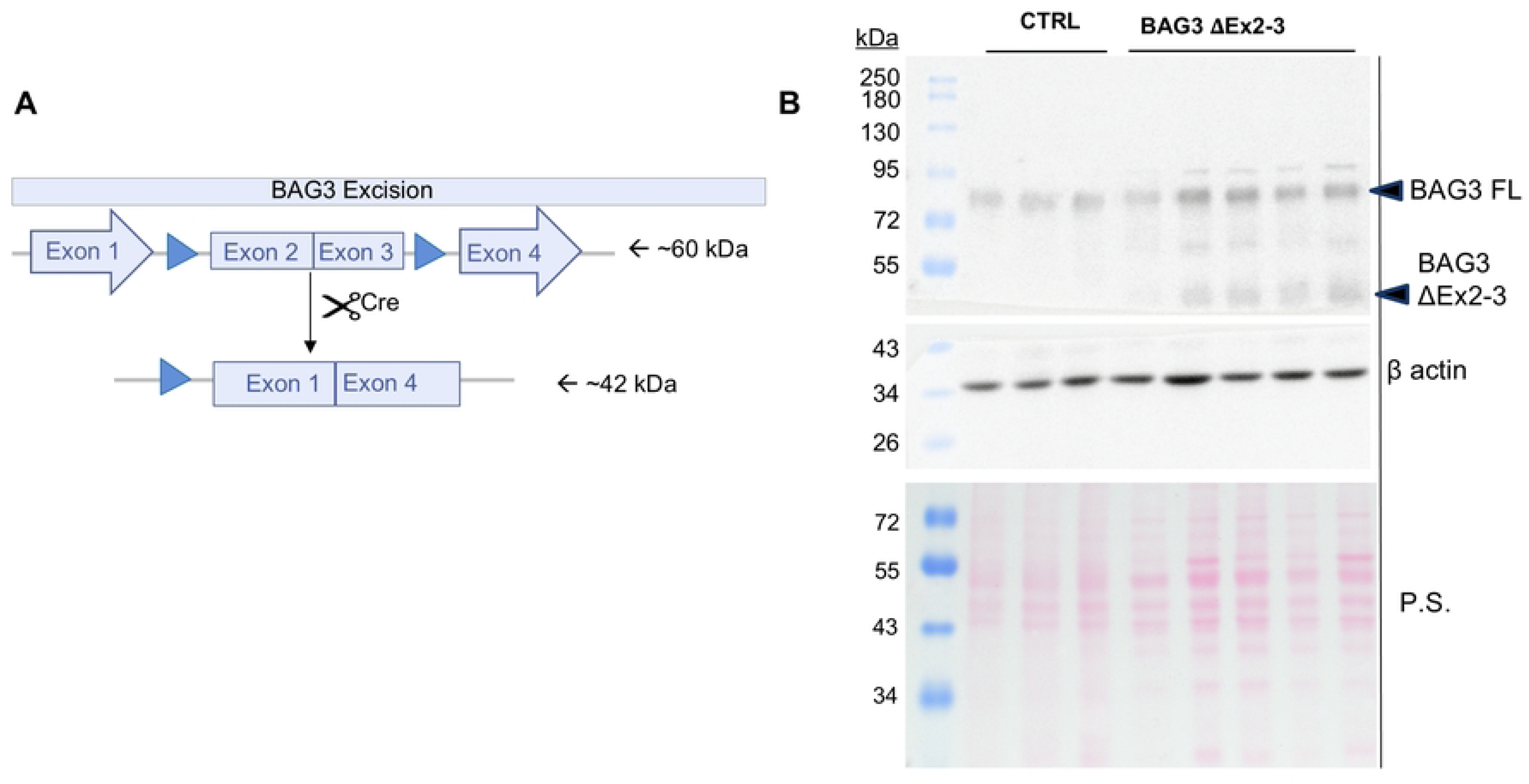
Confirmation of BAG3 recombination in hippocampal lysates. **(A)** Schematic for the molecular mechanism of BAG3 exon 2/3 excision. **(B)** Hippocampal lysates were immunoblotted for BAG3. Loading controls used were Beta-actin and Ponceau S (P.S.). n= 3 for CTRL, n= 5 for BAG3 ΔEx2-3. BAG3 FL denotes the location of the full-length BAG3 protein; BAG3 truncation denotes the location of the approximately 42 kDa truncated fragment produced by Cre recombinase-mediated excision of exons 2 and 3 of BAG3. The black line denotes where the blot was cropped to include only samples from CTRL and BAG3 ΔEx2-3 samples. There are three panels shown. The entire blot was first stained with Ponceau S, then rinsed with 3 five-minute washes with TBST. The blot was then cut between the 60 and 55 kDa molecular weight markers. The blot containing the higher molecular weight markers was stained with BAG3 and the blot containing the lower molecular weight markers was stained for beta-actin. For the BAG3-stained blot, the full-length BAG3 with a predicted molecular weight of 62 kDa typically migrates at 74-80 kDa [37]. Adobe Photoshop was used to align the in-color molecular marker with the black and white blots.

We next determined if we could detect a decrease in full-length BAG3 in neurons due to excision of the IPV domains by immunostaining with an antibody that recognizes an epitope in exons 2/3 of BAG3. NeuN was used to identify neurons. No significant difference in full-length BAG3 levels in neurons in the CA1 of BAG3 ΔEx2-3 mice compared to controls was observed (**Fig 4**). This was expected as the SLICK H model used to generate the BAG3 ΔEx2-3 mice has been observed to exhibit mosaicism in which some neurons undergo genetic recombination [29], while others do not due to various factors such as tamoxifen dosage and activation efficiency [29,35], position-effect variegation of the *Thy1* promoter [29,35,38], or differences between individual neurons in chromatin accessibility [39]. This mosaicism likely explains the observed presence of full-length BAG3 in neurons.

**Fig 4.**
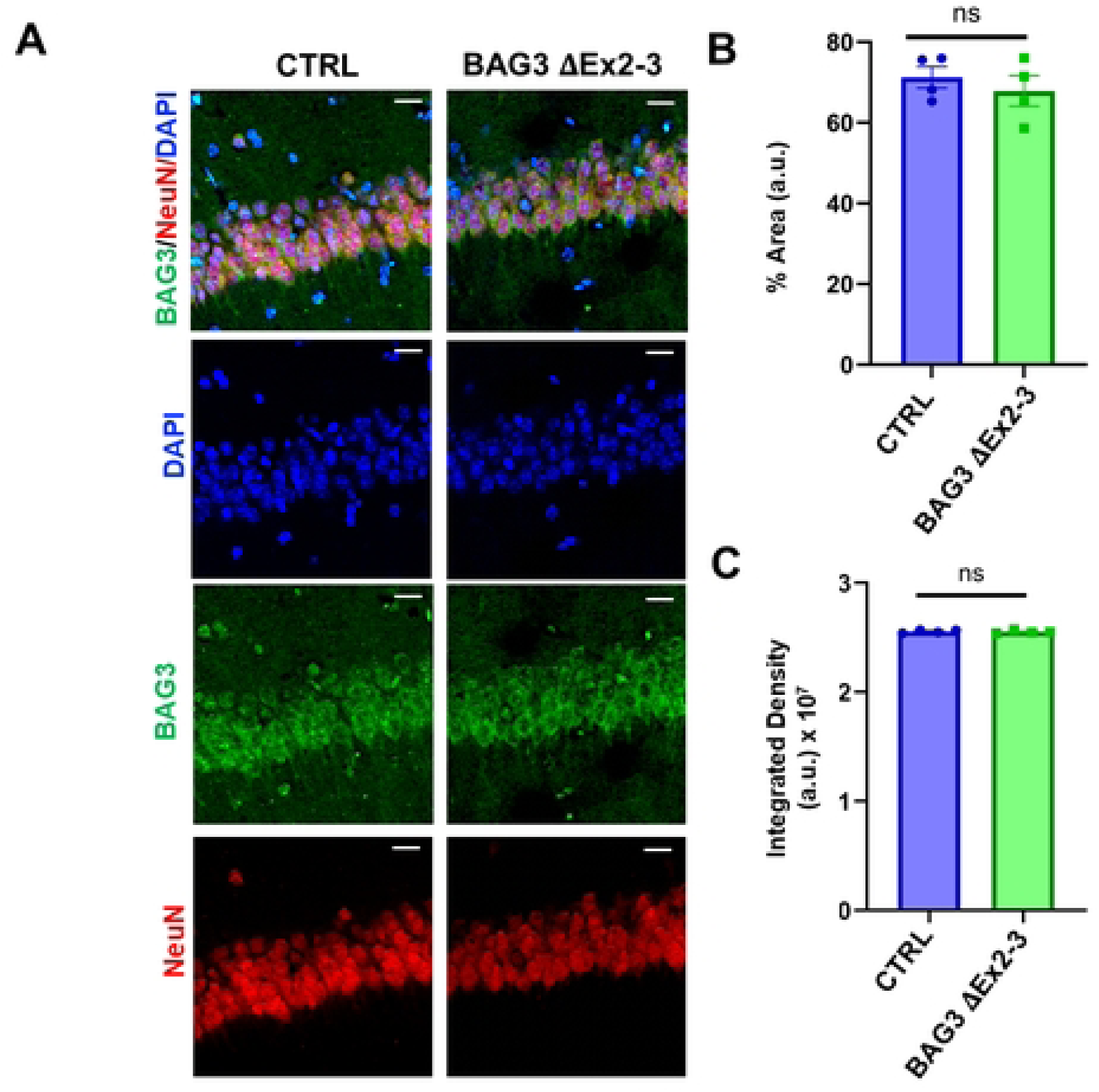
The levels of full-length BAG3 do not differ in control and BAG3 ΔEx2-3 neurons. **(A)** Representative images of the CA1 region of the hippocampus immunostained for BAG3 (green) and NeuN (red), a neuronal marker. Nuclei were counterstained with DAPI (blue). The BAG3 antibody recognizes an epitope in exons 2 and 3. Scale bar: 20 µm. **(B)** Relative density of NeuN was defined as the volume of the fluorescence-positive area/total area. **(C)** Integrated density of BAG3 in the colocalized area with NeuN was calculated as the mean fluorescence intensity of BAG3 multiplied by the area of the region of overlap between BAG3 and NeuN. Data are shown as mean +/- SEM; ns, not significant, p>0.05 (Welch’s t-test; p=0.4942 and p=0.7178, respectively). ImageJ was used for analysis.

### Microglia in neuronal BAG3 ΔEx2-3 mice exhibit an intermediate hyper-ramified morphology

Neuronal stress often results in increased microglial reactivity [40–42]. Given that BAG3 plays a key proteostatic role in neurons [36,43] and the critical role of the IPV motifs in mediating this function of BAG3 [15], we hypothesized that excision of the IPV domains of BAG3 would cause neuronal stress with a subsequent increase in glial reactivity. To investigate whether microglia experience increased reactivity in response to the loss of the IPV domains of BAG3 in neurons, Iba1 immunostaining was used. Microglia displayed distinct morphologies in the BAG3 ΔEx2-3 group that differed from the controls, with more elongated processes and increased ramifications near the distal ends of the processes (**Fig 5A-B**). Sholl analysis revealed increased intersections farther from the cell body, indicative of more branching at the distal end of microglia in the BAG3 ΔEx2-3 group (**Fig 5C-D**). Skeleton analysis revealed a significant increase in total process length per microglia **(Fig 5E**). Previous studies have suggested that in response to stimuli, microglia may adopt an intermediate morphology known as hyper-ramified or “bushy,” with increased process length [44] and increased branching at distal ends of the microglial processes [45]. This morphology is reflective of a distinct early-stage response to stress.

**Fig 5.**
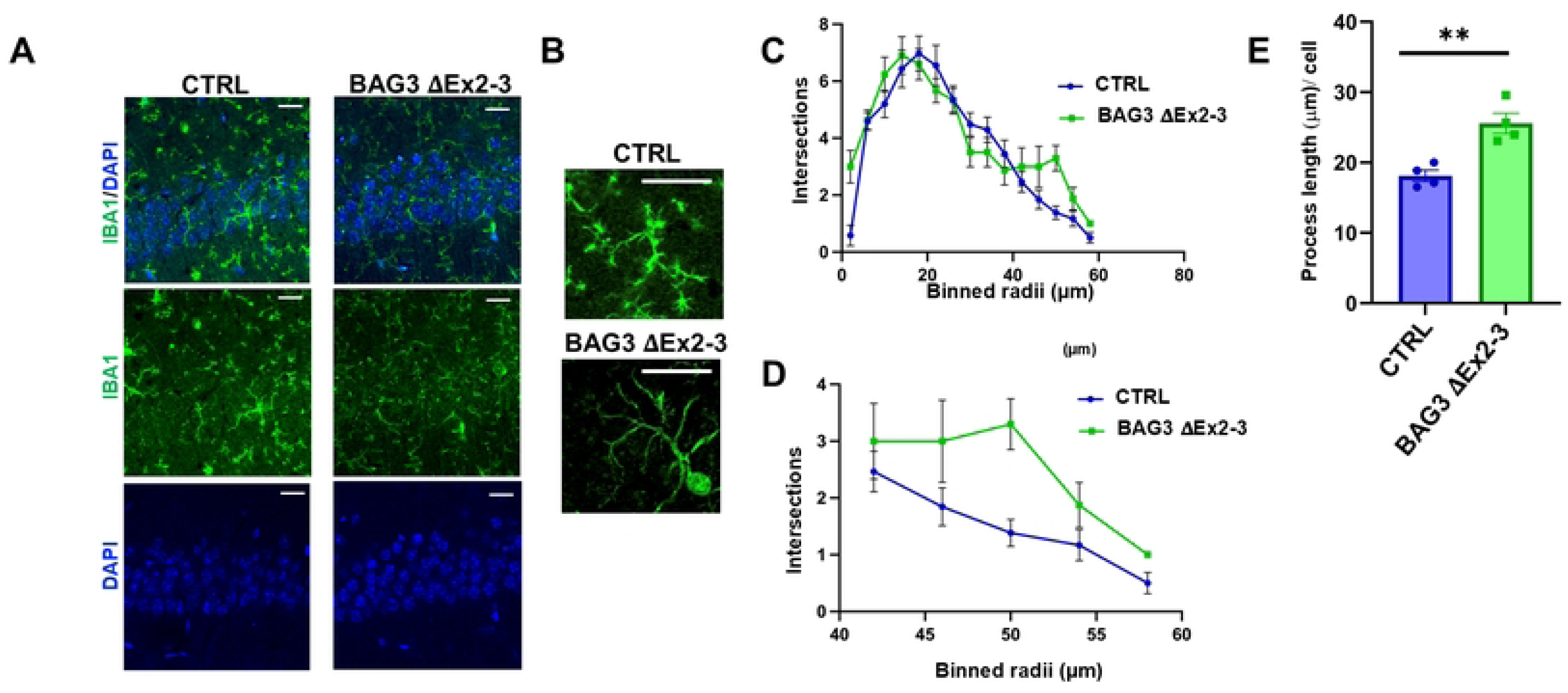
Neuronal BAG3 IPV deletion results in altered microglial morphology reflective of an intermediate reactive state. (**A**) Representative image of the CA1 region of the hippocampus immunostained for Iba1 to visualize microglia (green); cells were counterstained with DAPI for nuclei visualization (blue). Scale bar: 20 µm. (**B**) Representative images of microglial morphology. Scale bar: 20 µm. **(C)** Intersections per radius as quantified by Scholl’s across all radii (0-64 µm), n = 20. Data are displayed as mean +/- SEM. Radii were grouped in bins of 4 µm. Two-Way ANOVA (Mixed-effects model, matched values are spread across radii) determined no significant difference in intersections in the BAG3 ΔEx2-3 microglia across all radii compared to control (Radii p-value <0.0001, Group p-value = 0.1773, Radii x Group p-value = 0.1809). (**D**) Sub-group analysis of (C). Intersections per radius as quantified by Sholl analysis. Two-Way ANOVA (Mixed-effects model, matched values are spread across radii) determined a significant increase in intersections in the BAG3 ΔEx2-3 microglia at radii 42-60 compared to control (Radii p-value = 0.0175, Group p-value = 0.0041, Radii x Group p-value = 0.3624. Data are displayed as mean +/- SEM. (**E**) Process length per microglial cell was significantly increased in BAG3 ΔEx2-3 microglia as determined by skeleton analysis. Data are shown as mean +/- SEM; ** p < 0.01 (Welch’s t-test; p=0.0074).

### Reactive astrocytes are increased in neuronal BAG3 ΔEx2-3 mice

Given the apparent intermediate reactive state of the microglia, and the fact that activated microglia increase the reactive state of astrocytes [5], we next immunostained for GFAP and included BAG3 to determine whether there were any changes in BAG3 expression levels in astrocytes. No significant differences in BAG3 levels in astrocytes were observed in the CA1 region of control and BAG3 ΔEx2-3 hippocampi (**Fig 6)**. However, there was a significant increase in GFAP immunoreactivity in BAG3 ΔEx2-3 hippocampi, indicating an increase in astrocyte reactivity (**Fig 6B**).

**Fig 6.**
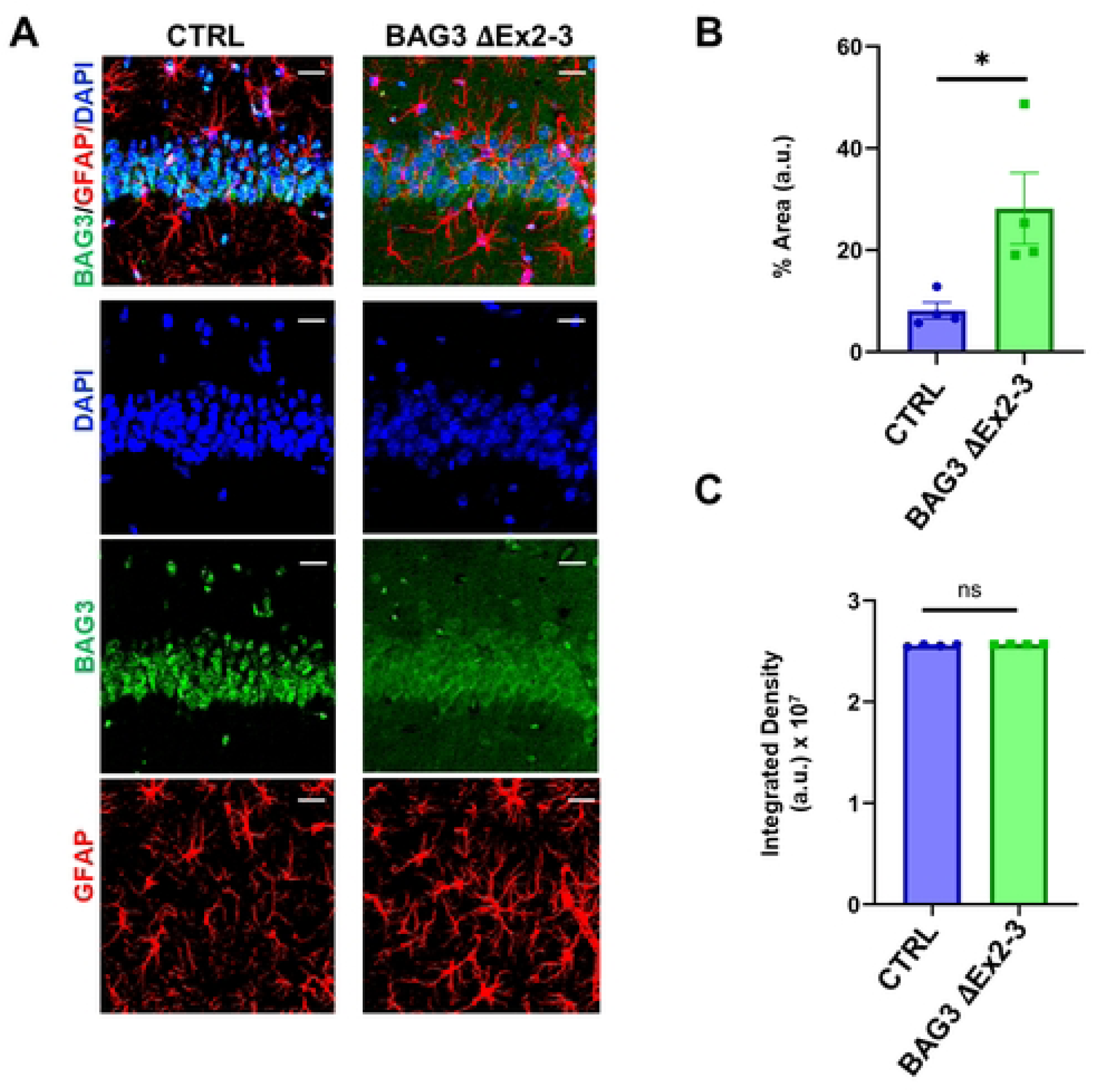
Astrocytic reactivity is increased in mice with neuronal BAG3 ΔEx 2-3. **(A)** Representative images showing BAG3 (green), DAPI (blue), or GFAP (red), a marker for astrocyte reactivity (red), immunostaining in the CA1 region of the hippocampus. Scale bar: 20 µm. **(B)** Relative density of GFAP defined as the volume of fluorescence positive area/total area. Data are shown as mean +/- SEM; *p < 0.05 (Mann-Whitney U test; p=0.0286). **(C)** Integrated density of BAG3 in colocalized area with GFAP calculated as the mean fluorescence intensity of BAG3 multiplied by area of the region of overlap between BAG3 and GFAP. GFAP immunoreactivity was significantly increased in neuronal BAG3 ΔEx2-3 hippocampus. Data are shown as mean +/- SEM; ns, not significant (Welch’s t-test; p=0.1691). ImageJ was used for analysis.

### Oxidative stress is increased in the neuronal BAG3 ΔEx2-3 hippocampus

Since we observed increases in reactive astrocytes and microglia in BAG3 ΔEx2-3 hippocampus, we next quantified the levels of 4-Hydroxynonenal (4-HNE) as an indicator of oxidative stress. 4-HNE staining is significantly increased in AD brains and may accumulate in astrocytes due to oxidative stress [5]. The mean fluorescent intensity of 4-HNE was significantly increased in BAG3 ΔEx2-3 mice compared to controls (**Fig 7**). Integrated density (**Fig 7C)** and percent area (**Fig 7D**) of 4-HNE were also found to be significantly increased in BAG3-recombined mice (BAG3 ΔEx 2-3) compared to controls.

**Fig 7.**
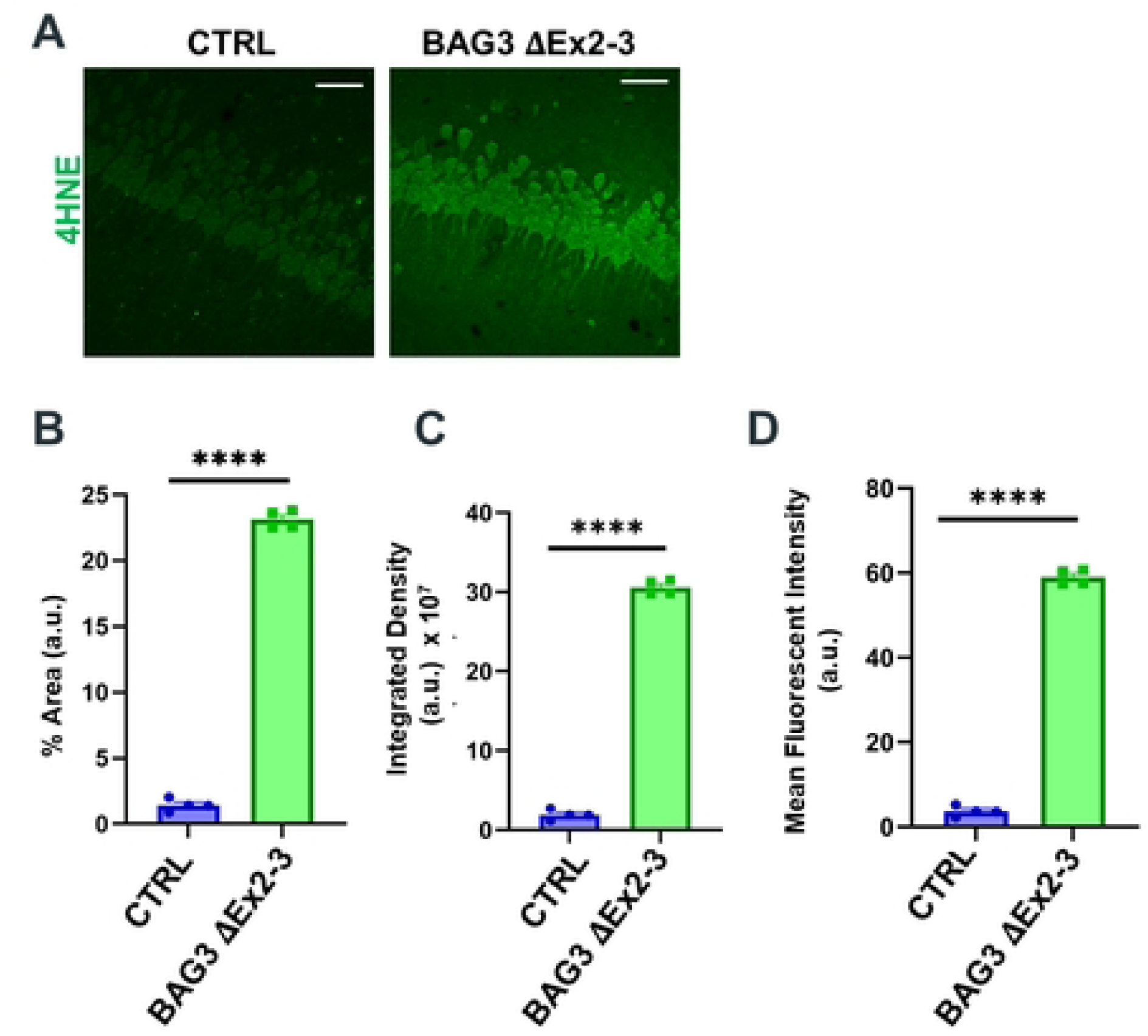
4HNE is significantly increased in neuronal BAG3 ΔEx2-3 hippocampus. **(A**) CA1 region of the hippocampus was immunostained and imaged for 4HNE (green). **(B)** Percent area of 4HNE in the region. **(C)** Integrated density of 4HNE in the region. **(D)** Mean fluorescent intensity of 4HNE was quantified. Data are shown as mean +/- SEM; data represent the mean ± SEM from 2 biological replicates; ****p<0.01 (unpaired Student’s t-test; p= 0.000000003286529, 0.000000003290287, 0.000000003289716, respectively). ImageJ was used for analysis. Scale bar: 20 µm.

This increase in oxidative stress was also assessed in the retrosplenial cortex (RSC), which is key for spatial navigation, memory, and contextual processing, and has been found to be affected in earlier stages of AD compared to the CA1 region [46–49]. The mean fluorescent intensity of 4-HNE was significantly increased in BAG3 ΔEx2-3 mice compared to controls (**S1 Fig**). Integrated density (**S1C Fig)** and percent area (**S1D Fig**) of 4-HNE were also found to be significantly increased in BAG3-recombined mice (BAG3 ΔEx 2-3) compared to controls.

### Expression of BAG3 ΔEx2-3 in neurons increases neuroinflammatory signaling

Previous studies have shown that BAG3 plays a role in suppressing NLRP3 inflammasome activity in the brain, in part by facilitating autophagy to degrade protein aggregates and suppressing the stress response [9]. Moreover, an earlier study found that reactive oxygen species trigger NLRP3 inflammasome activation [50]. Given the increase in 4-HNE in BAG3 ΔEx2-3 mice **(Fig 7 & S1 Fig**), samples were immunostained for NLRP3 to determine if the loss of the IPV domains of BAG3 in BAG3 ΔEx2-3 mice leads to increased neuroinflammatory signaling. NLRP3 was significantly increased in BAG3 ΔEx2-3 mice compared to controls in the CA1 region of the hippocampus (**Fig 8**). IHC was also used to assess whether BAG3-recombined mice have increased levels of apoptosis-associated speck-like protein containing a CARD (ASC). ASC is also a component of inflammasomes that links NLRP3 to effector pro-caspase-1 [51]. In contrast to NLRP3, ASC was not found to be significantly different between BAG3 ΔEx2-3 mice and controls, as determined by mean fluorescent intensity of ASC or the number of puncta **(S2 Fig).** Although the interaction between NLRP3 and ASC is required for activation of the inflammasome, this result is expected as NLRP3 is highly inducible in response to stressors, while ASC is constitutively expressed [52].

**Fig 8.**
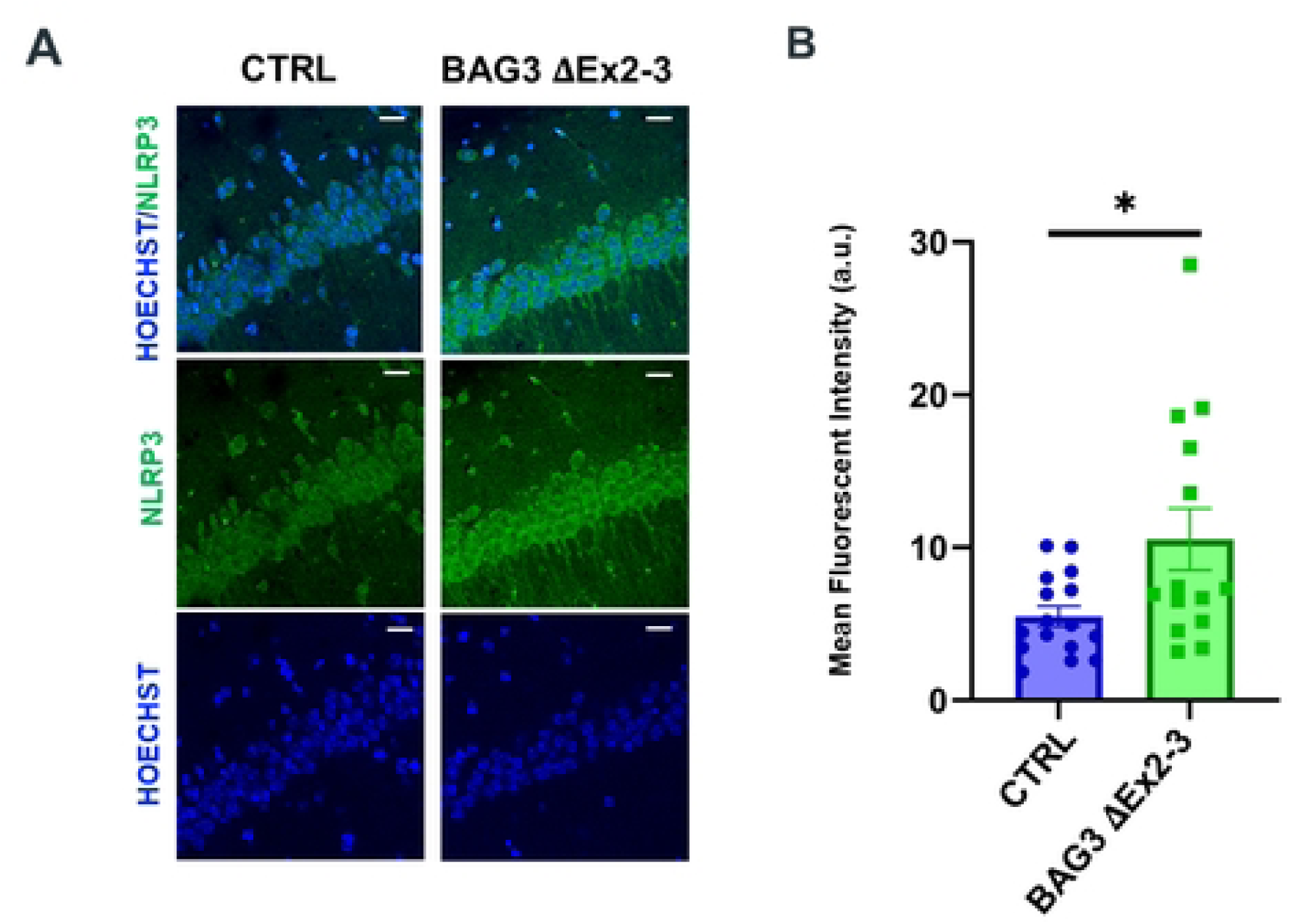
NLRP3 inflammasome levels are increased in BAG3 ΔEx2-3 hippocampi. **(A**) The CA1 region of the hippocampus was immunostained and imaged for NLRP3 (green) and counterstained with Hoechst for nuclei visualization (blue). Scale bar = 20 µm. **(B)** Mean fluorescent intensity of NLRP3 was quantified. Data are shown as mean +/- SEM; data represent the mean ± SEM from 2-3 biological replicates; *p <0.05 (Welch’s t-test; p=0.0304). ImageJ was used for analysis.

### Neuronal BAG3 ΔEx2-3 does not increase the levels of phosphorylated tau

BAG3 plays a role in facilitating the clearance of phosphorylated tau [30,31,43]. Therefore, we determined whether deletion of the IPV domain from BAG3 impacted the levels of phospho-tau. Immunostaining revealed that there was no significant difference in the levels of tau phosphorylated at Ser262, which shows increased phosphorylation in early stages of disease progression [53] (**Fig 9**). There was also no significant difference in tau phosphorylated at Ser396 and Ser404 (**S3 Fig**). These data indicate that in this model system, the presence of BAG3 ΔEx2-3 does not result in alterations in tau.

**Fig 9.**
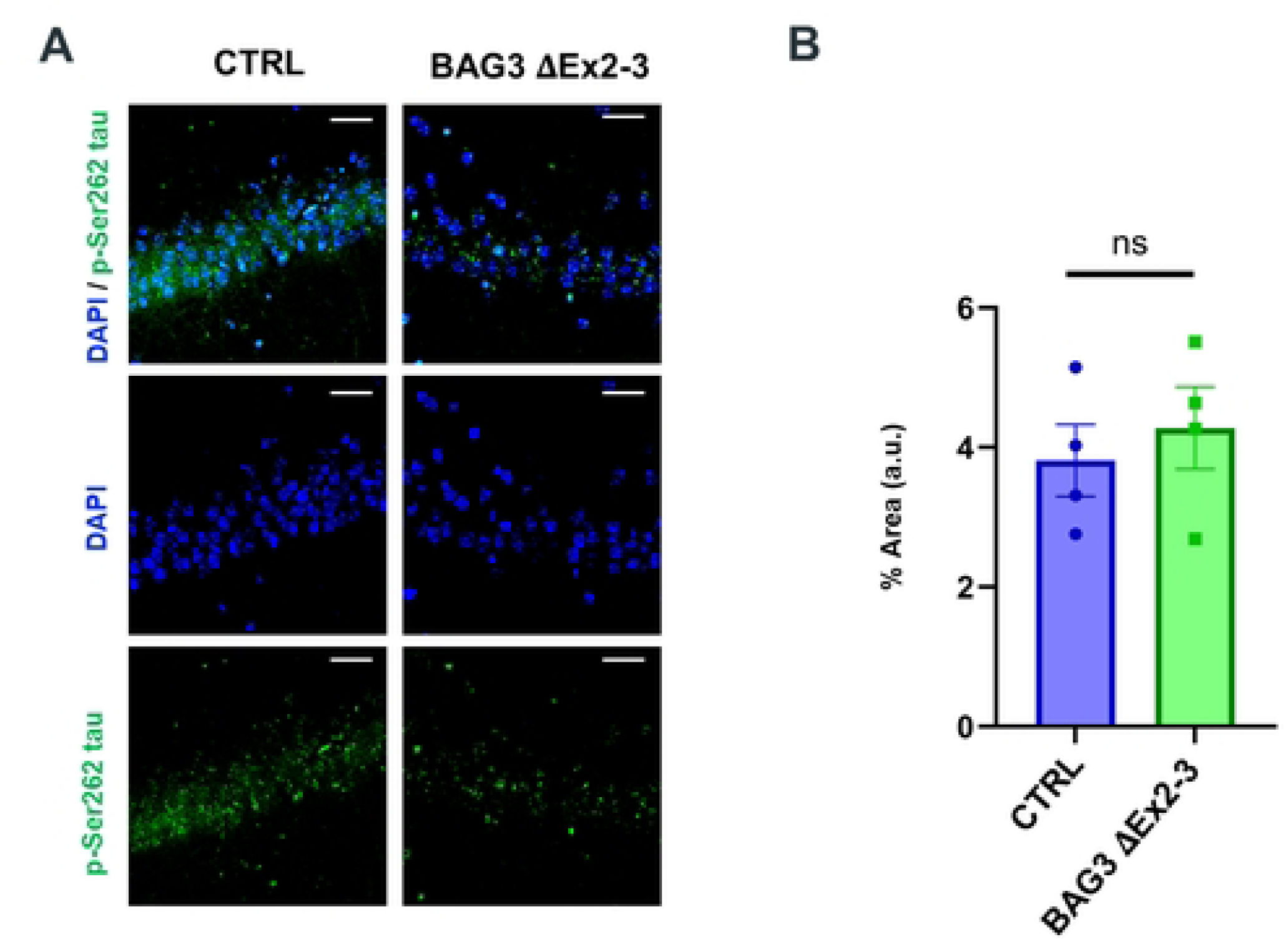
Immunohistochemical (IHC) Analysis and Quantification of pathogenic tau. **(A)** CA1 region of the hippocampus was imaged for phospho-tau phosphorylated at Ser 262 and counterstained with Hoechst (blue) for nuclei visualization. Scale bar: 20 µm. **(B)** The density of p-tau was defined as the volume of fluorescence-positive area/total area. Data are shown as mean +/- SEM, and represent the mean ± SEM from 2 biological replicates; ns, p > 0.05 (unpaired Student’s t-test; p=0.5745). ImageJ was used for analysis.

## Discussion

In this study, we assessed the role of the BAG3 IPV domains in neurons in autonomous and non-autonomous cell physiological processes. For these studies, we used mice from the International Knockout Mouse Consortium (C57BL/6N-Atm1Brd Bag3tm1c (EUCOMM)Hmgu/J) which were created to conditionally knock out BAG3 when crossed with mice expressing Cre recombinase. However, due to the placement of the loxP sites upstream of Exon 2 and downstream of Exon 3, Cre recombinase activity resulted in an in-frame deletion, resulting in BAG3 protein lacking the IPV domains (which are located within exons 2 and 3) [10]. We confirmed that Cre recombinase activity resulted in truncated BAG3 by using *Nestin-Cre; BAG3^fl/fl^* mice. In these mice, the Cre recombinase is active in neuronal and glial cell precursors, as well as neural stem and progenitor cells [34]. RNA was isolated and next-generation sequencing of the PCR-amplified cDNA confirmed that the resulting BAG3 product was missing exons 2 and 3, with the predicted protein encoding an in-frame fusion of exon 1 with exon 4 (BAG3 ΔEx2-3). Therefore, to determine the contribution of the BAG3 IPV domain to its function in neurons, we crossed the *BAG3^fl/fl^* mice with *Thy1-CreERT2* (SLICK-H line) [29] to generate *Thy1-CreERT2; BAG3^fl/fl^* mice. These mice were then treated with *tamoxifen* to induce Cre-mediated excision of the second and third exons of BAG3, an in-frame deletion that produces a mutant BAG3 without the IPV domains [29] (BAG3 ΔEx2-3). The production of this fragment in BAG3 ΔEx2-3 mice was confirmed by immunoblot analysis, which showed the presence of a low molecular weight fragment (∼ 42 kDa), although full-length BAG3 is also present. Furthermore, IHC of the hippocampus of wild-type and BAG3 ΔEx2-3 mice with an antibody that recognizes a BAG3 epitope in exons 2/3 did not show any significant differences. This result suggests that the excision of exons 2/3 in BAG3 upon tamoxifen treatment only occurs in a subset of neurons. This result was expected, as the SLICK H model can exhibit mosaicism wherein some neurons undergo genetic recombination [29], while others do not due to various factors [29,35,38,39]. Nonetheless, excision of the BAG3 IPV domains in a subset of neurons resulted in significant non-cell autonomous effects indicative of increased oxidative stress/neuroinflammatory signaling. Microglia in the neuronal BAG3 ΔEx2-3 group showed an intermediate state of reactivity [44]. These microglia can produce pro-inflammatory molecules like TNF and IL-1α, which promote a neurotoxic reactive astrocyte phenotype [5]. This reactive astrocyte phenotype is evidenced by an increase in GFAP, which we observed in neuronal BAG3 ΔEx2-3 mouse hippocampus. These data suggest that in neurons, the BAG3 IPV motif plays a significant role in maintaining cell health.

The BAG3 IPV domains (located at amino acids 87-101 and 200-213) [54] interact with the small heat shock proteins HSPB6 and HSPB8 [55]. HSPB8 has been shown to engage with the chaperone-assisted selective autophagy (CASA) complex to facilitate the clearance of misfolded and aggregated proteins via autophagy [56]. The BAG3-HSPB6 complex acts in a similar manner to the BAG3-HSPB8 complex to facilitate protein quality control [57], but is not as extensively studied as the BAG3-HSPB8 complex [58]. It can be speculated that the lack of BAG3 interaction with small heat shock proteins may lead to neuronal stress, resulting in glial activation. Intriguingly, when tau homeostatic signatures that correlated with a decreased propensity to form aggregates were identified, the two genes associated with an aggregate inhibitory phenotype were BAG3 and HSPB8 [59].

In addition to the increases in the reactivity state of microglia and astrocytes, there were other key indicators of increased oxidative stress in neuronal BAG3 ΔEx2-3 mice. 4-HNE is considered one of the major indicators of oxidative stress and has been shown to be significantly increased in AD brains [60,61], as well as in other neurodegenerative conditions [62]. In neuronal BAG3 ΔEx2-3 mice, 4-HNE immunostaining was substantially increased in both the CA1 and RSC. 4-HNE is a product of lipid peroxidation and a reactive aldehyde that can disrupt cell signaling and induce neuroinflammation [63].

Furthermore, 4-HNE has been shown to activate NF-κB signaling [63,64], and activation of NF-κB can result in increased expression of NLRP3, a component of the inflammasome [65,66]. Dysregulation of the NLRP3 inflammasome has been implicated in the progression of numerous neurodegenerative conditions, including AD [67]. Given these previous findings, it can be suggested that the increase in NLRP3 in neuronal BAG3 ΔEx2-3 mice may be due in part to the increase in 4HNE and, long-term, could contribute to neuroinflammation and neurodegenerative processes. Overall, the results of these studies indicate that the IPV domains of BAG3 play a crucial role in mediating its function. Deletion of these domains in a subset of neurons results in significant non-cell autonomous outcomes, as evidenced by increases in reactive glial cells, the lipid peroxidation product 4HNE, and NLRP3, a key component of the inflammasome. Future studies will focus on the mechanisms by which neuronal BAG3 ΔEx2-3 elicits these responses.

## Data Availability

The datasets generated and analyzed during the current study are publicly available in the Zenodo repository at https://doi.org/10.5281/zenodo.24453618.

## Acknowledgements

The authors would like to thank Joseph Irvin for assistance with ImageJ. The authors would like to thank Thomas Delgado and the members of the Ania Majewska lab at the University of Rochester Medical Center for their support with microglial immunohistochemical analysis. The authors would like to give special thanks to Peter Girardi and Joel Rodwell-Bullock for continuous support throughout the process.

## Supporting Information

**S1 Fig. Immunohistochemical (IHC) Analysis and Quantification of 4HNE RSC region. (A**) Retrosplenial cortex (RSC) region of the hippocampus was immunostained and imaged for 4HNE (green). Scale bar = 20 µm. **(B)** Percent area of 4HNE in region. **(C)** Integrated density of 4HNE in colocalized area. **(D)**. Mean fluorescent intensity of 4HNE was quantified. Data are shown as mean +/- SEM, and data represent the mean ± SEM from 2 biological replicates; ***, p<0.001 (unpaired Student’s t test; p= 0.0001). ImageJ was used for analysis.

**S2 Fig. Immunohistochemical (IHC) Analysis and Quantification of ASC (A**) Representative image of CA1 region of the hippocampus immunostained for ASC (green) and counterstained with Hoechst for nuclei visualization (blue). Scale bar: 20 µm. **(B)** Mean fluorescent intensity of ASC was quantified. **(C)** Number of ASC puncta in region. Data are shown as mean +/- SEM, and data represent the mean ± SEM from 2-3 biological replicates; ns, p>0.05 (unpaired Student’s t-test; p=0.3630 and 0.6652, respectively). ImageJ was used for analysis.

**S3 Fig. Immunohistochemical (IHC) Analysis and Quantification of pathogenic tau (A)** CA1 region of the hippocampus was imaged for phospho-tau phosphorylated at Ser 396 and 404 and counterstained with DAPI for nuclei visualization. Scale bar: 20 µm. **(B)** The density of p-tau was defined as the volume of fluorescence-positive area/total area. Data are shown as mean +/- SEM, and data represent the mean ± SEM from 2 biological replicates; ns, p > 0.05 (Mann-Whitney U test; p=0.9820). ImageJ was used for analysis.

